# Aerobic N_2_O-Reducing Bioreactor with *Stutzerimonas stutzeri* Encapsulated in Hydrogel Beads

**DOI:** 10.64898/2026.12.25.776782

**Authors:** Ankita Sikdar Sarkar, Paige Novak, Satoshi Ishii

## Abstract

Nitrous oxide (N_2_O) is a potent greenhouse gas and a primary stratospheric ozone-depleting agent. Traditional chemical remediation of N_2_O relies on expensive metal-based catalysts and high operating temperatures, while currently available bioremediation systems are limited to anaerobic conditions, as the enzyme responsible for N_2_O reduction, nitrous oxide reductase (Nos), is sensitive to oxygen. To overcome these limitations, this study used an aerobic N_2_O-reducing bacterium, *Stutzerimonas stutzeri* strain ZoBell, to develop an aerobic N_2_O-removing bioreactor. Bacterial cells were encapsulated in a poly(ethylene glycol) dimethacrylate (PEG) hydrogel matrix to prevent cell washout from the reactor. The bioreactor reduced 100 ppm (v/v) N_2_O at a rate of ∼3.4 × 10^−3^ ppm min^−1^ (10^9^ cells)^−1^ even when O_2_ was present at ∼18%. The rate was further enhanced by increasing the number of hydrogel beads encapsulating bacteria or the amount of electron donor (acetate) in the reactor. The PEG hydrogel beads encapsulating live *S. stutzeri* were active after 2 months of cold storage, retaining approximately 50% of their pre-storage N_2_O-reduction capacity. When connected to a laboratory-scale anammox bioreactor, our N_2_O-removing bioreactor reduced N_2_O emissions by ∼45%, showing strong application potential for N_2_O emission mitigation.

## Introduction

Nitrous oxide (N_2_O) is a potent greenhouse gas, with about a 300-fold stronger greenhouse effect than CO_2_ (Griffis et al., 2017). It is also a leading cause of stratospheric ozone destruction (Ravishankara et al., 2009). The atmospheric concentration of N_2_O has been increasing since the mid-20th century, mostly due to human activities (Tian et al., 2020). Major sources of N_2_O include agricultural fields, manure, nitric acid and adipic acid production facilities, and wastewater treatment plants (Tian et al., 2024; Tian et al., 2020). Numerous efforts have been made to minimize the emission of N_2_O from these sources (Davidson & Winiwarter, 2023; Guan et al., 2026; Maeda et al., 2025; Shimizu et al., 2000; Valipoor et al., 2025; Zhu et al., 2025). Source control, however, is not sufficient to decrease N_2_O levels. Currently, chemical catalysis is used to transform N_2_O into harmless nitrogen (N_2_) and oxygen (O_2_) gases (Zhuang et al., 2024). However, this reaction requires high-temperature conditions (>100-200°C), which limits its application to N_2_O-emitting industries. Alternative low-cost technologies for N_2_O removal are clearly needed.

Microbial N_2_O reduction is a potential alternative approach to remove N_2_O, in which bacteria reduce N_2_O to N_2_ gas at ambient temperatures. In fact, there are several reports of bioreactors that use microbial N_2_O reduction (Han et al., 2023; Maeda et al., 2025; Valipoor et al., 2025; Yoon et al., 2019; Yoon et al., 2017), mostly targeting N_2_O emitted during wastewater treatment processes. This N_2_O reduction can be part of the denitrification pathway, but some non-denitrifiers (e.g., DNRA bacteria) can also reduce N_2_O to N_2_ (Hallin et al., 2018). The reduction of N_2_O is carried out by nitrous oxide reductase (Nos), encoded by the *nos* gene cluster (Zhang et al., 2019). Nitrous oxide reductase is believed to be sensitive to O_2_. As a result, while bioreactors are promising for removing N_2_O, their N_2_O removal efficiency becomes low when O_2_ is present (Han et al., 2023; Maeda et al., 2025), most likely due to O_2_ sensitivity of nitrous oxide reductase (Kim et al., 2022).

A recent report showed that some N_2_O reducers have an efficient O_2_ scavenging mechanism and can reduce N_2_O even when O_2_ is present (i.e., aerobic N_2_O reduction) (Wang et al., 2023). Among those, *Stutzerimonas stutzeri* (formerly known as *Pseudomonas stutzeri* (Gomila et al., 2022; Lalucat et al., 2022)) strain ZoBell showed the fastest N_2_O reduction rate under ambient O_2_ conditions (i.e. 18% O_2_) (Wang et al., 2023). Nevertheless, aerobic N_2_O reducers have not been used in a bioreactor setting to remove N_2_O from gaseous emissions.

The objective of this study was to develop a laboratory-scale bioreactor for the efficient removal of atmospheric N_2_O under ambient atmospheric conditions. The eventual application of this proof-of-concept study is the removal of N_2_O from the off-gas of wastewater treatment plants, which can contain several hundred ppm of N_2_O and ∼18% O_2_ (Myers et al., 2021). If successful, a pathway will exist for further reactor optimization and field pilot testing.

## Materials and Methods

### Bacteria and growth media

*Stutzerimonas stutzeri* strain ZoBell (ATCC 14405) was obtained from the American Type Culture Collection. R2A broth (Teknova) and R2A agar (BD Difco) supplemented with 10 mM sodium acetate were used for routine maintenance and culturing of *S. stutzeri* strain ZoBell. For growth in bioreactors, we used a defined mineral medium (hereafter, referred to as mineral acetate medium) with the following composition: 0.82 g of sodium acetate, 0.28 g of K_2_HPO_4_, 0.22 g of KH_2_PO_4_, 0.50 g of MgSO_4_•7H_2_O, 1 g of NaCl, 5 mg of CaCl_2_•2H_2_O per liter. A trace elements mix (Vishniac & Santer, 1957) composed of 50 g Na_2_-EDTA, 22 g of ZnSO_4_•7H_2_O, 5.54 g of CaCl_2_•2H_2_O, 5.06 g of MnCl_2_.•4H_2_O, 5 g of FeSO_4_•7H_2_O, 1.1 g of (NH_4_)_6_Mo_7_O_24_•4H_2_O, 1.57 g of CuSO_4_•5H_2_O and 1.61 g of CoCl_2_•6H_2_O per liter was added at 1.2 mL per L of the mineral acetate medium.

### Encapsulation of bacteria in PEG beads

The encapsulation method was modified from Gutenberger et al. (2024). Briefly, single colonies of *S. stutzeri* grown an R2A agar plates were inoculated into 15 mL R2A broth in 20 mL anaerobic culture tubes and grown under a 100% (v/v) N_2_O atmosphere at 37°C for 36 h.

Cultures were then diluted 1:100 into fresh (1.5 L) mineral acetate medium supplemented with 1 g L^−1^ NH_4_Cl in a 2-L bottle and grown stirred with a magnetic stir bar at 5 rpm on a magnetic mixer (Fisher Scientific Themix Stirrer Model 120M) at room temperature (20 ± 2°C) for 9–12 h. N_2_O (100 ppm, v/v) in air was continuously injected into the growth medium using a ceramic diffuser (Boxtech) at 0.2 L min^−1^. Bacterial growth was monitored by measuring the optical density at 600 nm (OD_600_). The cells were harvested in the mid exponential phase of their growth (OD_600_ = 0.3 ± 0.09) and pelleted by centrifugation at 4000 × *g* for 20 min at 4°C. The resulting cell pellet was resuspended in 120 mL mineral acetate medium (without NH_4_Cl). The cell concentration of this suspension was estimated based on the OD_600_ value, assuming 1 OD_600_ = 5 × 10^8^ cells mL^−1^. To this suspension, poly(ethylene glycol) dimethacrylate (PEG) powder was added to a working concentration of 15% (w/v) and stirred until completely dissolved. Once clear, N,N-methylenebis(acrylamide), was added as a crosslinker to a concentration of 0.75% (v/v) and mixed until completely dissolved. Finally, N,N′,N′-tetramethyl ethylenediamine (TEMED) was added as an activator to a working concentration of 0.2% (w/v) followed by ammonium persulfate at 0.1% (w/v) to initiate polymerization. The mixture was immediately dispensed into 0.4-cm-diameter half spherical silicone molds to form uniform PEG hydrogel beads with an approximate volume of 0.5 mL each. These PEG hydrogel beads were washed three to four times with sterile deionized water and used for the bioreactor experiments. Bacteria-free PEG hydrogel beads were prepared to serve as abiotic controls and were made in the same manner but contained mineral acetate medium with no added bacteria.

### Design and operation of the N_2_O-removing bioreactor

A Corning ProCulture 2-L glass spinner flask with two side arms was used for the bioreactor (**Fig. 1**). Fresh mineral acetate medium with no added NH_4_Cl was supplied from one of the sidearms along with air containing 100 ppm N_2_O, while bioreactor effluent and off-gas were discharged from the other sidearm. No NH_4_Cl was added to the medium to minimize planktonic growth in the bioreactor that could clog the tubing used in the experiments. The bioreactor was filled with a varying number of bacteria-containing PEG hydrogel beads (231, 480 and 678 beads), depending on the experiment, which corresponded to 1.02, 1.56, and 6.96 × 10^11^ cells per reactor, respectively. The maximum working volume was maintained at 1.5 L, including the volume occupied by the hydrogel beads. The reactor was continuously stirred at 5 rpm with a magnetic stir bar.

**Figure 1.**
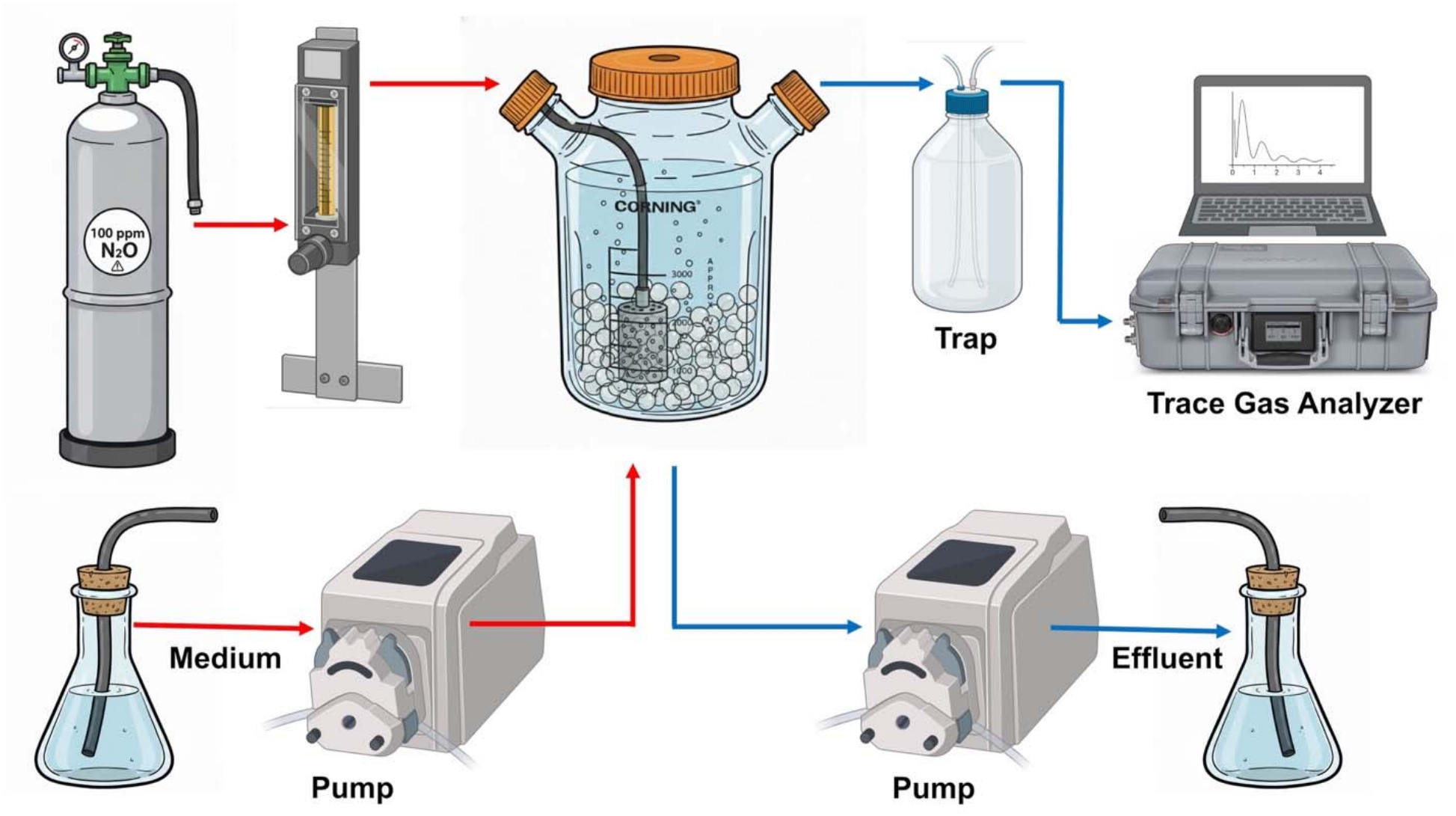
Schematic diagram of the N_2_O-removing bioreactor. Air containing 100 ppm N_2_O was continuously injected into the reactor filled with mineral acetate medium and PEG hydrogel beads containing *S. stutzeri* ZoBell. The N_2_O concentration in the off gas from the bioreactor was measured using a LI-COR LI7820 Trace Gas Analyzer.

The N_2_O-removing bioreactor was operated in either batch or continuous mode, depending on the experiment. For continuous operation, fresh medium was supplied and spent medium was discharged at the same rate (3–10 mL min^−1^, depending on the experiment) using a multichannel peristaltic pump (Masterflex Ismatec Reglo 2.0). The resulting hydraulic retention time (HRT) varied between 2.5 – 8.33 h. Air containing 100 ppm N_2_O was continuously injected into the medium using a ceramic diffuser (Boxtech Nano-refiner diffuser) at 0.3 L min^−1^. The off-gas was connected to a LI-7820 N_2_O/H_2_O Trace Gas Analyzer (LI-COR) via a moisture trap and pressure release chamber for the continuous monitoring of N_2_O.

To measure the N_2_O removal rate, bioreactor operation was changed from continuous to batch mode every 24 hours for a period of 1 h. During batch mode operation, peristaltic pumps were turned off to stop feeding/discharging the medium. Feeding of air was also stopped, and the off-gas line was connected, after going through the LI-7820 gas analyzer, to the gas inlet of the bioreactor to recirculate the gas, using the internal pump of the LI-7820 gas analyzer. Liquid samples (15 mL) were collected right before and after the batch mode of operation, filtered through 0.45-µm-pore membrane filters (Startorius), and frozen at –20°C until they were analyzed for acetate concentrations.

Experiments were performed to test the effect of biomass quantity, acetate loading, and encapsulant storage on the N_2_O reduction rate. In brief, reactor was run with different number of hydrogel beads containing *S. stutzeri* (231, 480, and 678 beads/reactor), which corresponded to 1.02, 1.56, and 6.96 × 10^11^ cells/reactor, respectively. Acetate loading was increased by changing the acetate concentration in the mineral acetate medium from 10 to 20 mM and/or by increasing flow rate of the medium from 5 to 7 and 10 mL min^−1^. To evaluate the effects of long-term storage, reactor’s N_2_O reduction rate was measured before and after storing the beads (containing 3.25 × 10^8^ cells) in mineral acetate medium at 4°C for 60 days.

### Treating the off gas from an anammox bioreactor with the bioreactor

To determine efficacy of our N_2_O-removing bioreactor for practical application, we connected it to the off-gas line of the a laboratory-scale anaerobic ammonia oxidation (annamox) bioreactor previously developed (Peterson et al., 2017). This anammox bioreactor was configured as a sequencing batch reactor (SBR) fed with 1.5 L of sterile synthetic wastewater (van de Graaf et al., 1996) every 12 h. The SBR was cycled with a 20 min fill, 11 h react time, 30 min settling period, and 10 min decant. The total N loading was 9.4 mmol N every 12 hrs. The working volume of the anammox bioreactor was 6 L with 200-mL headspace. The anammox bioreactor was operated at 30°C.

The baseline N_2_O emitted from the anammox bioreactor was first determined by connecting the off-gas line of the anammox bioreactor to the LI 7820 Trace Gas Analyzer. The outlet of the LI 7820 Trace Gas Analyzer was connected to the gas inlet of the anammox bioreactor to recirculate the gas. After obtaining the baseline N_2_O emission data, the off-gas line of the anammox bioreactor was plumbed into the inlet gas line of the N_2_O-reducing bioreactor containing freshly prepared PEG hydrogel beads containing *S. stutzeri* (757 beads = a total of 3.44 × 10^10^ cells per reactor). The off-gas line of the N_2_O-reducing bioreactor was connected to the LI 7820 Trace Gas Analyzer to continuously measure the N_2_O concentration. The outlet of the LI 7820 Trace Gas Analyzer was connected to the gas inlet of the anammox bioreactor to again recirculate the gas.

Dissolved N_2_O in 6 L of the reactor medium was calculated based on N_2_O concentration in the headspace (200 mL) of the reactor by using the Bunsen absorption coefficient and Henry’s law as described previously (Ishii et al., 2011). The proportion of total N load (NH_4_^+^ and NO_2_^−^) reduced to N_2_O in the anammox bioreactor was calculated by dividing the total amount of N in gaseous and dissolved N_2_O produced during the 12-h SBR cycle by total N load (9.4 mmol) to the anammox bioreactor.

### Acetate analysis

Acetate concentration was measured using an ion chromatograph (Metrohm 930 Compact IC Flex System) equipped with a Metrosep A Supp 5 column (150 mm length × 4.0 mm inner diameter) and a suppressed conductivity detector. Filtered samples (2 mL) were run in the eluent (3.2 mmol L^−1^ of sodium carbonate and 1.0 mmol L^−1^ of sodium bicarbonate) at a flow rate of 0.75 mL min^−1^. When the ion chromatograph was down, dissolved organic carbon (DOC) was measured and used as the acetate concentration. This is deemed valid because acetate was the sole carbon source in the medium, hydrogel beads were stable and undegraded during the experiment, and no visible growth of bacteria was observed in the medium. The DOC concentration was measured using an Elementar TOC Select Combustion Analyzer at the Research Analytical Laboratory, University of Minnesota.

## Data Analysis

The N_2_O data were processed <u>using</u> File Viewer Software v1.0.5 (LI-COR). Graph generation and statistical analysis (Student’s t test) were performed using GraphPad Prism version 10.6.1.

## RESULTS

### Reduction of N_2_O by *S. stutzeri* encapsulated in PEG hydrogel beads

Encapsulated *Stutzerimonas stutzeri* strain ZoBell (480 beads = 3.25 × 10^8^ cells per reactor) showed stable N_2_O reduction in a reactor condition (medium flow rate of 5 mL min^−1^) with the rate of 0.34 ± 0.07 ppm min^−1^ (= 2.18 ± 0.45 ppb min^−1^ 10^9^ cells^−1^) (**Fig. 2**). N_2_O reduction was negligible (< 0.03 ppm min^−1^) when the experiment was repeated with bacteria-free hydrogel beads.

**Figure 2.**
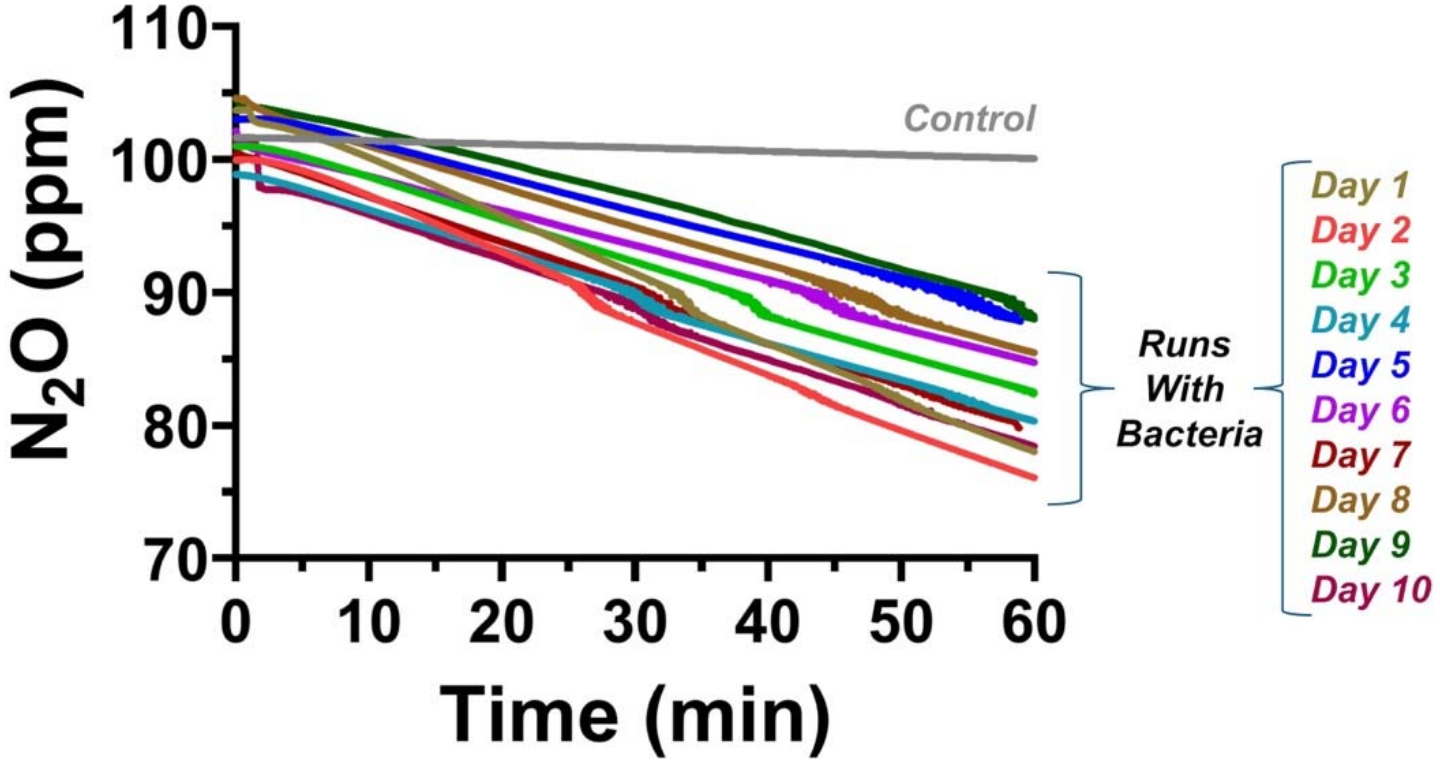
Reduction of N_2_O by *S. stutzeri* ZoBell encapsulated in PEG hydrogel beads in the bioreactor under aerobic conditions. A control run was performed using bacteria-free hydrogel beads. N_2_O reduction was measured over 1 h intervals for 10 consecutive days.

### Impact of bacteria numbers on N_2_O reduction rate

To clarify the relationship between cell amount and N_2_O reduction rate, the bioreactor was operated with different numbers of bacteria-containing PEG hydrogel beads. As the number of beads increased from 231 beads to 480 and 678 beads/reactor, the N_2_O reduction rate significantly increased (*p* < 0.001) by 2.3- and 4.5-fold, respectively (**Fig. 3**). This indicated that the N_2_O removal rate scaled roughly proportionally with the number of *S. stutzeri* cells in the bioreactor.

**Figure 3.**
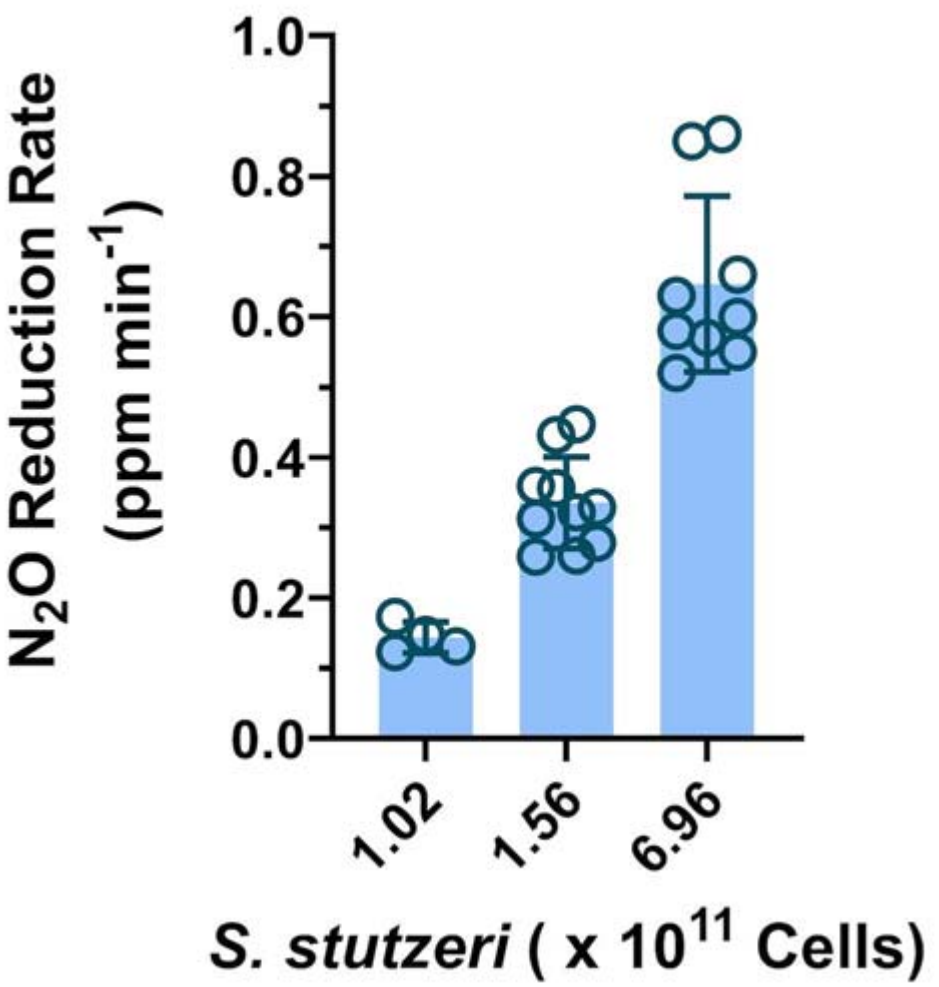
N_2_O reduction rates of the bioreactor with different numbers of PEG hydrogel beads encapsulating *S. stutzeri* ZoBell. Mean +/- SD of at least four measurements are shown as bars with error bars, while data from individual measurements are shown as open circles.

### Acetate as a limiting factor in N_2_O reduction

When we increased the flow rate of the medium from 5 mL min^−1^ to 7 mL min^−1^ and 10 mL min^−1^, the N_2_O reduction rate increased significantly (*p* < 0.001) by 2.3- and 4-fold, respectively (**Fig. 4**), suggesting the occurrence of substrate limitation. Because N_2_O availability was unlimited, the most likely substrate limiting the N_2_O reduction rate was acetate, an electron donor for the reaction.

**Figure 4.**
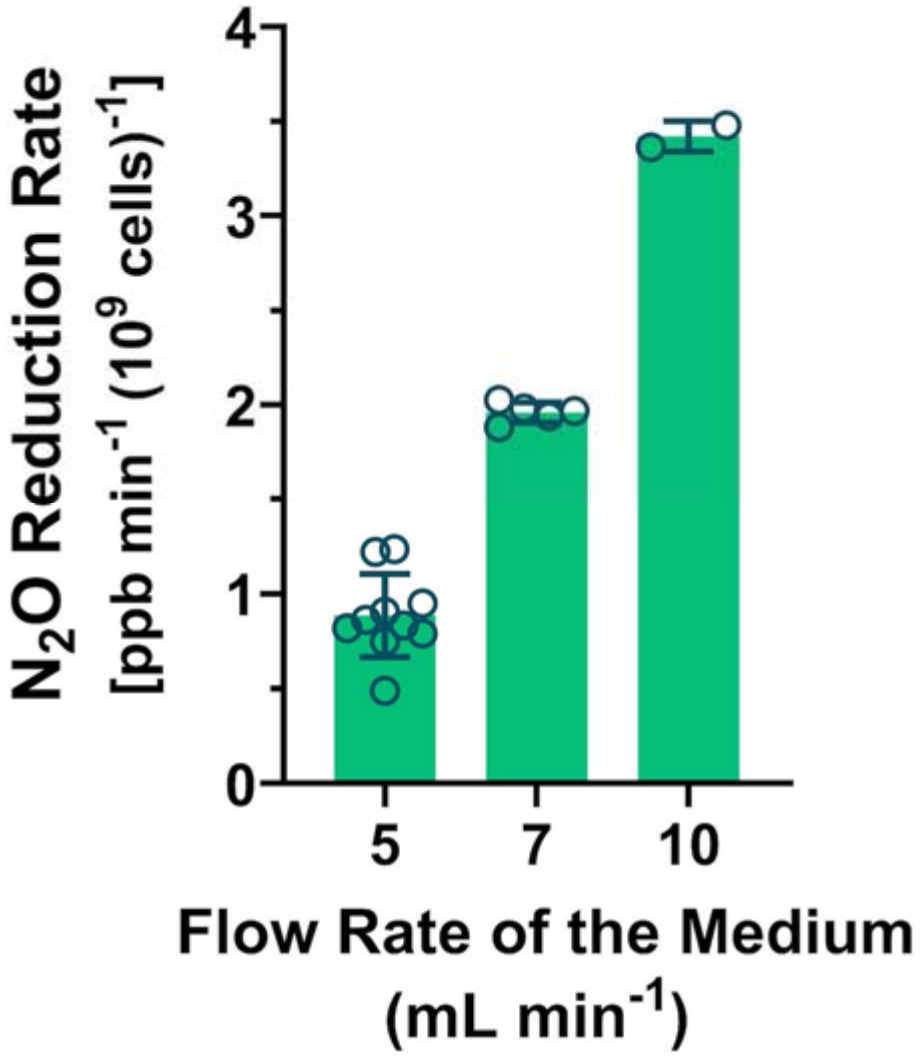
N_2_O reduction rate of the bioreactor with a fixed number of PEG hydrogel beads encapsulating *S. stutzeri* ZoBell (6.96 × 10^11^ cells) and different flow rates of the mineral acetate medium. Mean +/- SD of ten, five and two samples for 5, 7, and 10 mL min^−1^, respectively, are shown as bars with error bars, while data from individual experiments are shown as open circles.

To further evaluate this, we increased the influent acetate concentration from 10 mM to 20 mM and operated the bioreactor with the flow rates of 5, 10, and 20 mL min^−1^. As shown in **Fig. 5**, the N_2_O reduction rate increased as the acetate consumption rate increased (r^2^ = 0.54), suggesting saturation kinetics that were limited by acetate availability to a maximum around 2-3 ppm min^−1^. It should be noted, however, that the acetate consumption rate was calculated based on the two-point measurements (0 and 60 min); therefore, the actual acetate consumption rates might be faster than reported in this study. More work is needed to further clarify the N_2_O reduction capacity as a function of biomass and acetate supply.

**Figure 5.**
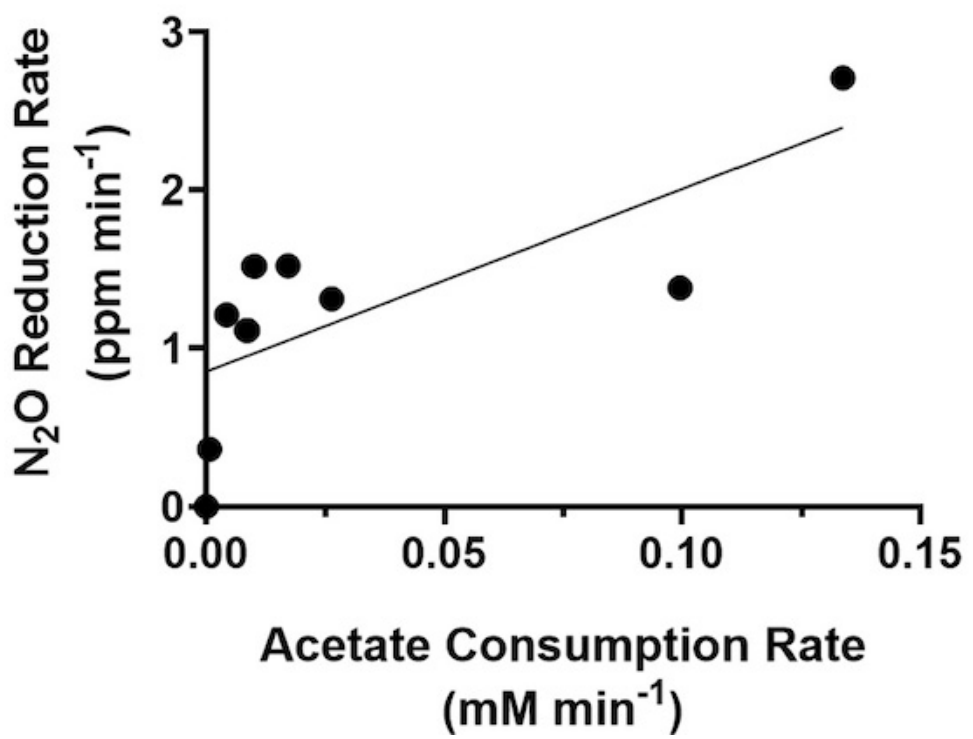
Correlation between N_2_O reduction and acetate consumption rates of the bioreactor. The line represents a Pearson’s correlation coefficient (r^2^ = 0.54).

### Effects of long-term storage of bacteria-containing PEG hydrogel beads on N_2_O reduction

To determine the effects of long-term storage of bacteria-containing PEG hydrogel beads on the physical stability and N_2_O reduction performance, we stored the beads in mineral acetate medium at 4°C for 60 days after measuring their initial N_2_O reduction performance for 17 days in the bioreactor (0.38 ± 0.05 ppm min^−1^, n=5). The physical and mechanical characteristics of the beads seemed robust and stable after the 60-day storage period, as determined by inspection and their ability to maintain their physical integrity in the experiment performed after storage. The stored bacteria-containing PEG hydrogel beads encapsulating bacteria also reduced N_2_O, with a mean N_2_O reduction rate of 0.19± 0.01 ppm min^−1^ (n=5), which was significantly lower than the pre-storage rate (*p* < 0.01 by t-test with Welch’s correction).

### Removal of N_2_O emitted from a laboratory-scale anammox reactor

The N_2_O emitted from the laboratory-scale anammox bioreactor was 114.7 ± 12.9 ppm during two monitored 12-h SBR cycles (**Fig. 6A**), corresponding to 0.19% of the total N load to the anammox bioreactor. When off-gas from the anammox bioreactor was treated with our N_2_O-removing bioreactor, the overall quantity of N_2_O emitted decreased to 49.9 ± 0.7 ppm during three additional 12-h SBR cycles (**Fig. 6B**), corresponding to 0.82% of the total N load to the anammox bioreactor. This represents a statistically significant (*p* < 0.01) reduction of 44% in overall emissions.

**Figure 6.**
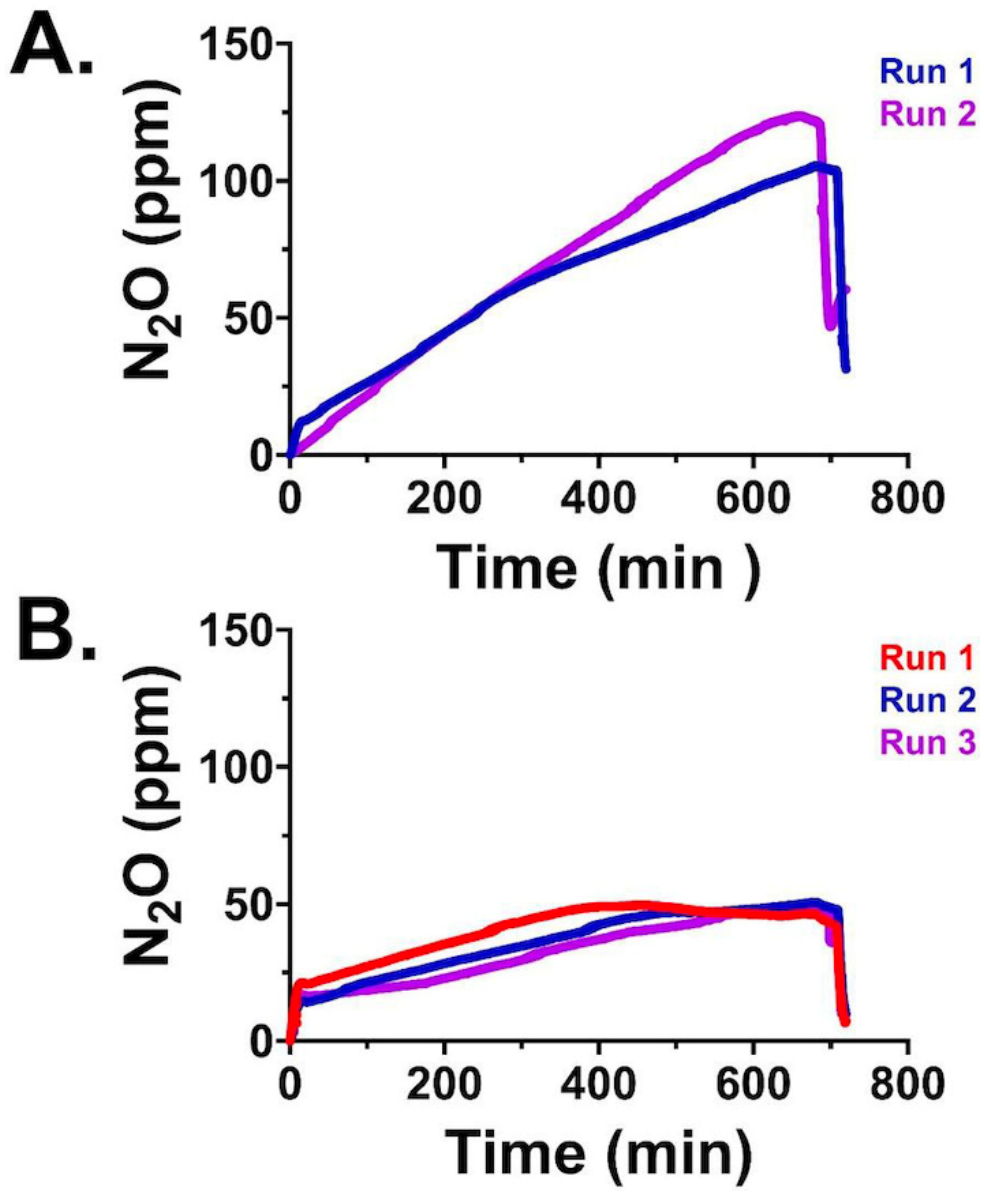
Reduction of N_2_O emissions from a laboratory-scale anammox reactor. (A) N_2_O emissions from the anammox reactor during two 12-h cycles of operation (i.e., baseline N_2_O emission) and (B) N_2_O emissions from the anammox reactor during three 12-h cycles after passing through the N_2_O-removing bioreactor.

## DISCUSSION

The primary objective of this study was to design and evaluate a laboratory-scale bioreactor for the efficient removal of atmospheric N_2_O under aerobic conditions. A fundamental challenge in continuous-flow bioreactors is cell washout, which can destabilize planktonic configurations at high media flow rates (Kurzbaum et al., 2020). To mitigate this, *S. stutzeri* strain ZoBell was encapsulated in PEG hydrogel beads. Our observations showed that the PEG encapsulation successfully maintained bacterial viability while providing the mechanical robustness required for long-term bioreactor operations, similar to previous studies (Wang et al., 2021). Furthermore, the PEG hydrogel beads demonstrated exceptional structural stability during long-term storage, exhibiting no visible deterioration, swelling, or structural integrity loss after a 60-day storage period at 4°C. Although the N_2_O reduction rates decreased by approximately 50% post-storage, the preservation of substantial baseline metabolic activity without the addition of any specialized nutrients or preservatives highlights the potential of PEG as a robust and reliable encapsulation matrix for N_2_O-reducing bacteria such as *S. stutzeri* ZoBell, in agreement with previous reports on the encapsulation of bacteria in PEG hydrogel beads (Burke et al., 2019; Candry et al., 2024; Fairbanks et al., 2009).

The reactor’s N_2_O reduction rate was a function of the number of beads present (i.e., biomass amount) and acetate availability (i.e., electron donor), suggesting that a desired N_2_O reduction rate can be achieved by changing these parameters. Indeed, successful N_2_O mitigation was demonstrated when connecting our N_2_O-removing bioreactor to a laboratory-scale anammox bioreactor. Although N_2_O emissions from anammox processes are relatively low compared with other large-scale N-removal processes such as denitrification and nitrification, it still produces a significant amount of N_2_O (Kartal et al., 2010). While the O_2_ concentration in the off gas from anammox reactors is usually low (Lin et al., 2022), this approach should be viable when reactor off gas mixes with air as well. The data obtained in this study could be used for future reactor optimization and scale-up.

Our aerobic N_2_O-removing bioreactor offers clear operational advantages over traditional biological gas-treatment systems reported in the recent literature. Conventional biofiltration layouts, such as the multi-stage configurations evaluated by Yoon et al. (2019) or the down-flow hanging sponge matrices described by Maeda et al. (2025), face inherent mass-transfer and thermodynamic limitations. Because N_2_O reduction of typical denitrifying mixed cultures are highly sensitive to O_2_ inhibition, traditional biofilters must rely on passive gas diffusion into thick, saturated biofilms to establish localized anaerobic niches where the nitrous oxide reductase (Nos) enzyme can function. In contrast, our bioreactor circumvents the oxygen inhibition bottleneck by leveraging *S. stutzeri* ZoBell, which can efficiently reduce N_2_O under aerobic conditions (Wang et al., 2023). By eliminating the need to maintain delicate, micro-aerophilic biofilm gradients, our system achieved a highly efficient mass-transfer profile, yielding a N_2_O removal rate of ∼0.34 ppm min^−1^ (2.18 ± 0.45 ppb min^−1^ 10^9^ cells^−1^) under a 0.3 ml L^−1^ injected stream of 100 ppm N_2_O in air. As such, our bioreactor approach has a strong potential for mitigating N_2_O emissions from various point sources, such as wastewater treatment plants and manure storage sites.

## Acknowledgements

Funding for this project was provided by the Minnesota Environment and Natural Resources Trust Fund as recommended by the Legislative-Citizen Commission on Minnesota Resources (LCCMR) and by the MnDRIVE Initiative of the University of Minnesota.

We thank Amara Jackson and Erin Surdo for their help with the ion chromatography analysis.

